# Three-Dimensional Microanatomical Reconstruction of the Human Inner Ear Using Deep-Learning Segmentation: Application of CODA to Sensorineural Hearing Loss in Otosclerosis

**DOI:** 10.64898/2026.12.08.771793

**Authors:** Jai K. Khurana, Patrik P. Brunner, Abbie K. Hall, MengYu Zhu, Alicia M. Quesnel

## Abstract

**Background:** Human temporal bone (hTB) histology enables clinical-pathological correlation, yet three-dimensional (3D) quantitative analyses are constrained by labor-intensive manual segmentation. CODA/CODAvision is an open-source pipeline combining deep-learning segmentation with serial-image registration to reconstruct histologic datasets, initially demonstrated in the pancreas. We adapt it to hTBs. We investigate sensorineural hearing loss (SNHL) in otosclerosis, which affects approximately one-third of patients. We hypothesized that (1) endosteal involvement is associated with mixed/SNHL and worse bone conduction (BC) thresholds, and (2) among cases with mixed/SNHL, greater lesion volume and endosteal involvement are associated with worse BC thresholds.

**Methods:** HTBs with otosclerosis and a histologic normal were included. Cases with mixed/SNHL (BC thresholds >90th percentile for age/sex at ≥2 frequencies) were reconstructed. U-Net models were trained on a normal specimen (bone, organ of Corti, stria vascularis, other soft tissue, endolymph/perilymph) and one with otosclerosis (bone, soft tissue, endolymph/perilymph, otosclerosis). Eleven specimens trained a generic otosclerosis model. Segmentation was evaluated by precision/recall and histopathologist review. CODA and Amira registrations were compared.

**Results:** All models achieved per-class precision, recall, and accuracy >95%. Amira rigid least-squares registration produced better alignments. Reconstruction fidelity varied with structure size: organ of Corti and stria vascularis were limited by false-positive errors and interpolating 180µm gaps, whereas otosclerosis lesions were reconstructed reliably. Of 59 hTBs with otosclerosis, 38 had mixed/SNHL. Mixed/SNHL was present in 23/38 (60.5%) cases with endosteal involvement and 15/21 (71.4%) without (p=0.571), and BC pure tone average did not differ (p=0.189). Among mixed/SNHL cases, those with endosteal involvement had greater total lesion volumes (median 14.6 [IQR 8.6–43.8] vs. 4.8 [IQR 3.3–5.4] mm^3^, p<0.001). Greatest endosteal involvement clustered near 1 and 16 kHz. Neither surface area of endosteal involvement nor lesion volume correlated with BC thresholds at any frequency (p>0.05).

**Conclusions:** CODA/CODAvision can be adapted to hTB histology, enabling accurate segmentation and 3D reconstruction of otopathology. In the first correlation of 3D otosclerosis morphometry with ante-mortem audiograms, BC thresholds were not associated with endosteal involvement or lesion volume, suggesting these alone may be insufficient to explain SNHL in otosclerosis. This framework provides a scalable foundation for novel 3D histopathologic study of otologic disease.

## Introduction

Archival collections of serially sectioned human temporal bones are a unique resource for correlating clinical otologic phenotypes with cellular and anatomical pathology. The study of human temporal bones has contributed substantially to the understanding of sensorineural (SNHL) and conductive hearing loss (CHL) as well as vestibular dysfunction (1–4). Because the relevant structures are three-dimensional (3D) and spatially convoluted, questions concerning the connectivity, surface area, volume, and the tonotopic distribution of pathology are increasingly answered through 3D analysis rather than isolated 2D sections (2, 5–7).

Despite this shift, most quantitative temporal bone studies rely on measurements derived from manual segmentation, which require a histopathologist to trace structures of interest across dozens of serial sections. Three groups of techniques are typically used to obtain 3D structural information from the temporal bone, each with limitations. First, digitized histology slides enable 3D reconstruction through segmentation of serial sections in visualization software, such as Amira (Thermo Fisher Scientific). However, this approach is labor-intensive, and the segmentation step particularly scales poorly with high quantities of tissue classes or specimens. Second, micro-computed tomography (µCT) provides rapid, 3D data, but does not distinguish certain soft-tissue classes from one another and lacks cellular resolution (8, 9). Synchrotron radiation phase-contrast imaging allows high-fidelity reconstruction of cochlear structures but is limited in access to facilities and cannot yet be used for all cellular-level structures (6). Finally, optical coherence tomography and related optical methods offer non-destructive, in some cases in vivo, imaging (10–12). However, these are currently constrained in penetration depth and their ability to classify the full range of otologic tissue types.

CODA is a published pipeline for reconstructing hematoxylin and eosin (H&E) stained serially sectioned tissues (13, 14). It combines deep-learning semantic segmentation of tissue classes with a novel registration approach to assemble a labeled 3D structure from which volumes and spatial relationships can be quantified. CODA was originally demonstrated in soft tissues, such as pancreatic tissue and has since been combined with spatial genomics, transcriptomics, and antibody-based staining (15–20). The original study trains a new model for each specimen, except for one generic model developed for labeling nerves. CODAvision was developed as a Python-based implementation of CODA’s MATLAB-based segmentation module with a graphical user interface and performance across histology, magnetic resonance imaging, and computed tomography (14).

CODAvision is one of many automated segmentation pipelines for H&E histology (21, 22). Tools such as Cellpose are effective for nuclear and cellular segmentation, but do not provide the same custom semantic segmentation of specific tissues (23). Interactive tools such as QuPath require minimal annotation, though may not be as suited for subtle differences in tissue types. CODAvision was directly compared to and showed superiority over QuPath and nnU-Net on mouse lung histology, especially for cases of certain subtle or unique anatomical structures (14). Paid licensed software, such as Dragonfly 3D World, offers guided deep-learning segmentation with multiple architectures, though it has a set number of architectures. CODAvision is open-source and offers customizable architecture that can be implemented into the Python backbone.

The temporal bone specimens in our collection differ substantially from the tissues on which CODA and CODAvision were initially developed. First, single specimens of temporal bones contain heterogeneous tissue, such as otic capsule bone, membranous structures, neural and ganglion tissue, and fluid compartments. Second, our specimens are celloidin-embedded bones, meaning they are more robust than paraffin-embedded soft tissues and therefore have less processing distortion. Third, the majority of archival human temporal bone collections have only every tenth section stained with H&E, with the intervening sections reserved for additional stains or immunohistochemistry (24). This produces large inter-section gaps (180 µm), which exceed the maximum distance evaluated for registration in the original CODA study and pose a particular challenge for reconstructing microscopic tissues. Finally, our collection spans decades, introducing variability in staining and processing across cases.

To demonstrate the research utility on a defined disease, we focus on otosclerosis, a disorder characterized by abnormal remodeling of the endochondral bone of the otic capsule and a common cause of conductive hearing loss (25). Otosclerosis is a particularly suitable application for CODA because the small dimensions of the cochlea and otosclerosis lesions relative to CT slice thickness limit spatial resolution and reliable evaluation by other modalities (26). Despite decades of research, there is limited investigation of 3D reconstruction and quantitative analysis of histologic specimens with otosclerosis, likely in part due to the time-consuming nature of manual segmentation (27–30). Though otosclerosis is traditionally associated with CHL, one third of patients may also have SNHL (31). SNHL is thought to develop through multiple interacting mechanisms, such as hydrolytic enzymes from metabolically active bone, and inflammatory mediators such as TNF-α entering the perilymph (32). Histologically, SNHL in otosclerosis has been shown to be associated with hyalinization of the spiral ligament, atrophy of the stria vascularis, and loss of cochlear hair cells (33, 34). Endosteal involvement has been proposed as one mechanism, as otospongiotic foci may communicate with the cochlear lateral wall through interconnected canaliculi (35–39). However, previous analyses of SNHL using 2D analysis have reported conflicting findings regarding whether endosteal involvement is associated with SNHL (27, 40–43). Bloch and Sørensen previously demonstrated the value of 3D histologic reconstruction of otosclerosis foci, demonstrating volumetric decline toward capsular periphery (30). Using design-based stereology, they quantified otosclerotic volumes and showed that otosclerotic bone is concentrated closest to the inner ear space (44). Our study is additive, with quantitative measurements of endosteal involvement, mapping lesion location along the cochlea to characteristic frequency, and correlating these measurements with clinical data, including ante-mortem audiograms.

We sought to (i) determine whether the CODA/CODAvision framework can be trained to register and segment temporal bone histology; (ii) identify suitable tissue types and structures in the cochlea where CODA is useful; (iii) assess how well a trained model generalizes to previously unseen specimens; and (iv) demonstrate broader research utility by using the resulting pipeline to quantitatively and tonotopically investigate 3D spatial and volumetric correlates of SNHL in otosclerosis. We hypothesized that (1) endosteal involvement is associated with mixed/SNHL and worse bone conduction (BC) thresholds, and (2) among cases with mixed/SNHL, greater lesion volume and endosteal involvement are associated with worse BC thresholds.

## Methods

### Specimens and histologic processing

All temporal bones with histologically confirmed otosclerosis were obtained from the Massachusetts Eye and Ear Otopathology Laboratory Collection (Mass General Brigham IRB 2021P001593), in conjunction with the National Institute on Deafness and Other Communication Disorders National Temporal Bone, Hearing and Balance Pathology Resource Registry. Specimens were removed, fixed in formalin, decalcified, and embedded in celloidin. Sections of 20 µm were cut and every tenth section was stained with hematoxylin and eosin (24). Sections were mounted and digitized with an Aperio AT2 scanner (Leica Biosystems).

### Annotation and segmentation

A rectangular centered on the cochlea was cropped from each whole-slide image to reduce GPU memory load. Annotations were drawn in Aperio ImageScope and imported to CODAvision. Following CODAvision instructions, approximately 20 annotation regions per class were placed on each of the training and testing sections, with annotations distributed across the spatial and morphological diversity of each class (13, 14).

Three models were developed (Fig. 1). Model 1 was trained on a histologically normal case. Tissue classes included bone (otic capsule and surrounding cortical bone), organ of Corti, stria vascularis, other soft tissue (e.g., vasculature, nerve), and perilymph/endolymph. Model 2, an otosclerosis model, was trained on one specimen with tissue classes of otosclerosis, bone, soft tissue, and perilymph/endolymph. Finally, Model 3, a generic otosclerosis model, was trained on eleven otosclerosis cases (including the prior otosclerosis case) using the same tissue classes. In CODAvision settings, whitespace was removed from bone, soft tissue, and otosclerosis labels.

**Figure 1.**
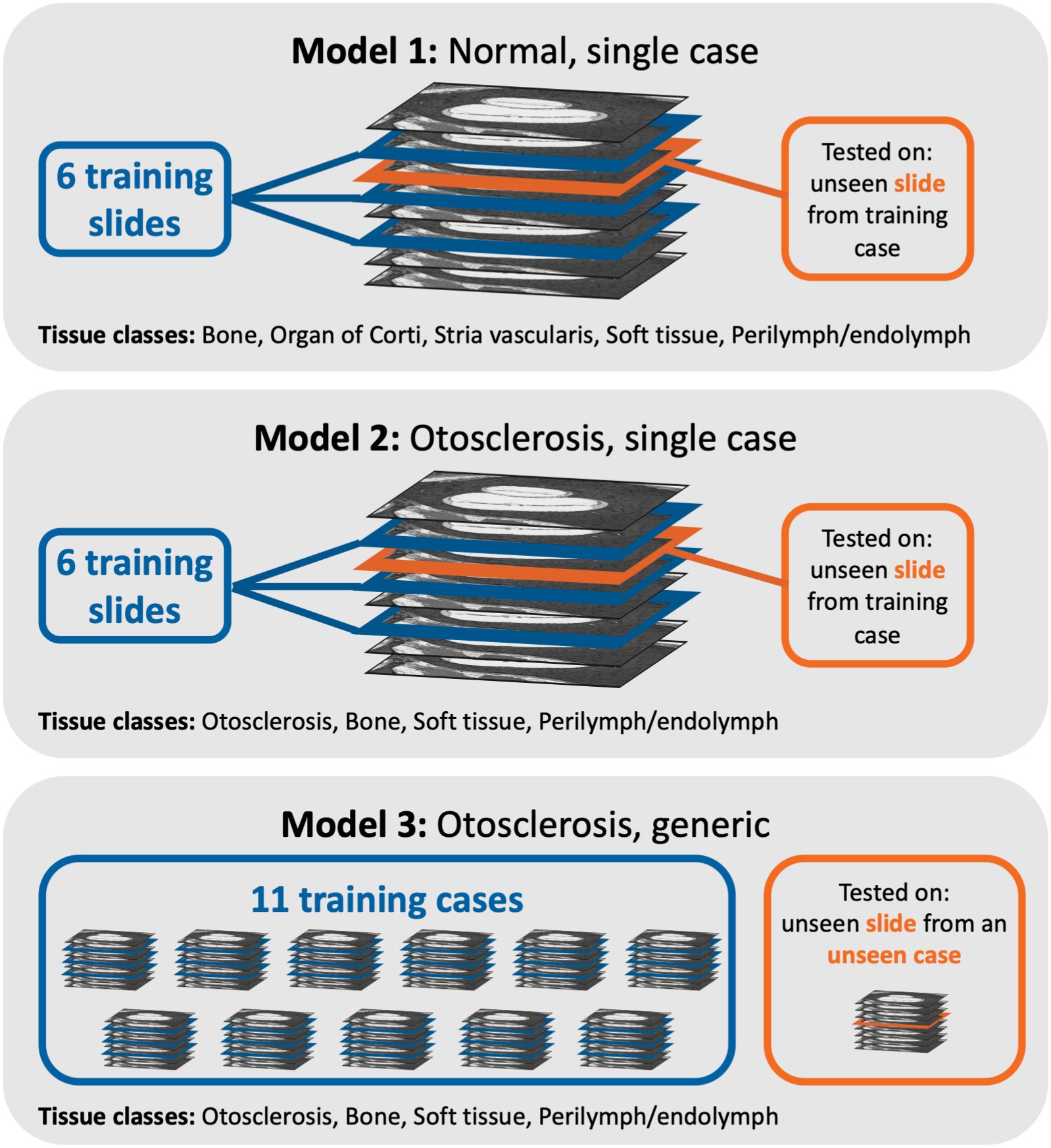
Three models were successfully trained with increasing complexity. Model 1 was trained on 6 annotated H&E sections from one histologically normal temporal bone. Model 2 was trained on 6 sections from one temporal bone with otosclerosis. Models 1 and 2 were tested on a section unseen during the training process from the same specimen they were trained on. Model 3 was trained on 11 specimens with otosclerosis and tested on a section from a specimen not included in training. *Alt text: Schematic of three models trained. Models one and two each use six training slides and one testing slide from a single temporal bone. Model three uses eleven cases for training and a single, previously unseen case for testing*.

Semantic segmentation models were trained using the default U-Net architecture provided by CODAvision. Images were tiled into 1024 x 1024 pixel patches at a resolution of 1 µm/pixel. Training used 30 training tiles, 15 validation tiles, 8 mask evaluations, and a batch size of 4. All other training parameters were not altered. Model training and application were executed on a workstation with 128GB RAM and an NVIDIA Quadro RTX 6000 GPU, running Windows 11.

Segmentation quality was evaluated with pixel-level precision and recall against previously unseen slides for the single-case models and against a previously unseen case for the generic. Additionally, visual inspection of classified slides by a histopathologist played a significant role in evaluating segmentation quality, as described by the CODA authors.

### Registration

Two registration approaches were compared. The default automated CODA pipeline registers all sections to a central reference slice on downsampled, grayscale-filtered images. Global rigid alignment is completed by computing Radon transforms of the fixed and moving sections, with the cross-correlation maxima yielding the rotation angle and translation. Then, an elastic registration step is performed where local rigid registrations computed on a grid of image tiles are interpolated into a nonlinear displacement field and smoothed with a Gaussian filter (13). As an alternative, Amira (Version 2024.1; Thermo Fisher Scientific) was employed for semi-automatic registration using the Align Slices tool with the least-squares method.

### 3D reconstruction

Registered label stacks were imported into Amira for manual editing, 3D reconstruction, and quantification. Following inspection by a histopathologist, incorrect labels were removed using a connected-components size exclusion filter and the segmentation editor. To account for the unstained sections not represented in digitized slides, 9 virtual unstained sections were inserted and interpolated between each pair of stained sections in Amira (45). Volume and surface area calculations were computed using Amira.

For the applied analysis of SNHL in otosclerosis, cases were evaluated by histologic review for cochlear endosteal involvement. Near the hook region, vestibular involvement was not included, defined as the area beyond where the scala media ends. The mixed/SNHL cases were reconstructed in 3D. To assign characteristic frequencies, a Basis-spline was created by labeling points along the pillar cells with a modified Greenwood equation fit, and the presence of endosteal involvement along these points was measured (46, 47).

### Cohort selection and audiometric classification

The otosclerosis analysis was structured in two parts, including (1) an evaluation of whether SNHL was associated with endosteal involvement and (2) if measured lesion volume or surface area of endosteal involvement correlated with bone conduction (BC) thresholds.

Cases were excluded if they had a prior otologic surgery, significant noise exposure, basilar skull fracture, Meniere’s disease, or no audiogram within 20 years of death. Demographic and clinical characteristics were collected. SNHL was defined audiometrically as cases with BC thresholds worse than the 90^th^ percentile for age and sex at two or more frequencies. The normative data were derived from the International Organization for Standardization (ISO 7029:2017), which has been used in numerous studies for age-related hearing loss (48). As in prior literature of audiometry in otosclerosis, we assumed that the otologically normal individuals in these populations did not have conductive or mixed hearing loss as ISO only reports air conduction values (31, 49). Furthermore, all reported audiometric data were adjusted for age and sex by subtracting the 50^th^ percentile threshold reference value (based on patient age at audiogram and sex) from the patient’s value, meaning a patient with identical hearing to the 50^th^ percentile reference value would have a reported value of 0 dB. To correct for the Carhart effect given the absence of surgery, 5, 10, 15, and 5 dB were subtracted from the BC threshold at 0.5, 1, 2, and 4 kHz frequencies when there was an air-bone gap (31, 50, 51). If the threshold was recorded as “no response at limit,” the threshold was estimated as the limit plus 5 dB, as in prior analyses. Therefore, in this analysis, we used 70, 75, 80, and 80 dB as thresholds for 0.5, 1, 2, and 4 kHz when the audiogram documented “no response at limit” (31, 52).

### Statistical Analysis

Proportions of cases with mixed/SNHL hearing loss (defined by >90^th^ percentile BC thresholds at 2 or more frequencies) were compared between the endosteal and non-endosteal groups using Fisher’s Exact Test. Results are reported with the conditional odds ratio with exact 95% confidence interval and the risk difference with Newcombe 95% confidence interval.

ISO-corrected BC pure tone average (PTA, calculated as average at 500 Hz, 1000 Hz, 2000 Hz, and 4000 Hz) and lesion volume was compared between cases with and without endosteal involvement using Wilcoxon Rank Sum, as the volumes were right-skewed and thresholds at the audiometric limit were assigned substituted values. Results are reported as the Hodges-Lehmann median difference with 95% confidence interval. Correlations between BC per-frequency thresholds and lesion measurements were assessed using Spearman rank correlation, with cases with missing thresholds at a given frequency excluded from that frequency only. All tests were two-sided with α = 0.05. No adjustment for multiple comparisons was added in this analysis, as no frequency comparison reached significance before adjustment. Two ears from the same donor may not be independent, so analyses were repeated including one randomly selected ear per bilateral donor, which was repeated 1,000 times to ensure results did not depend on selected ear. Analyses were performed in RStudio (R Version 4.5.3).

## Results

Fifty-nine temporal bones from 47 donors with histologically confirmed otosclerosis were identified as meeting inclusion criteria and one histologically normal case was selected.

### Segmentation of normal (Model 1) and otosclerotic bone (Model 2)

In Model 1, we reconstructed a histologically normal temporal bone. Per-class, pixel-level precision and recall for bone, organ of Corti, stria vascularis, other soft tissue, and endolymph/perilymph each exceeded 95%, surpassing the 85% benchmark recommended by the developers of CODA (Table 1; Fig. 2A). Overall accuracy was 97.9%, above the recommended 95% (Table 1). However, the quality of the 3D reconstructions varied due to the cumulative effects of segmentation errors and inter-slide gap relative to the size of the specimen. The organ of Corti and stria vascularis were successfully segmented in the raw segmentation output, but the labels also contained false-positive pixels and gap regions due to section spacing (180 µm) (Fig. 2A). For the organ of Corti and stria vascularis, the quantity of misclassifications relative to the overall small size of the structures meant that processing steps (connected-component size filtering, interpolation) could not readily reconstruct these structures, leading to fragmented structures that were not suitable for reliable quantitative morphometry (Fig. 2A). As an alternative method to interpolation for small structures, we additionally attempted the use of InterpolAI, an optical flow-based model from the developers of CODA with demonstrated efficacy in H&E stained slides (53). However, the resulting interpolations did not provide sufficient accuracy for segmentation of microanatomical features (Supplement Fig. 1). Nonetheless, otosclerosis lesions were substantially larger than these structures, and therefore able to be reconstructed reliably.

**Figure 2.**
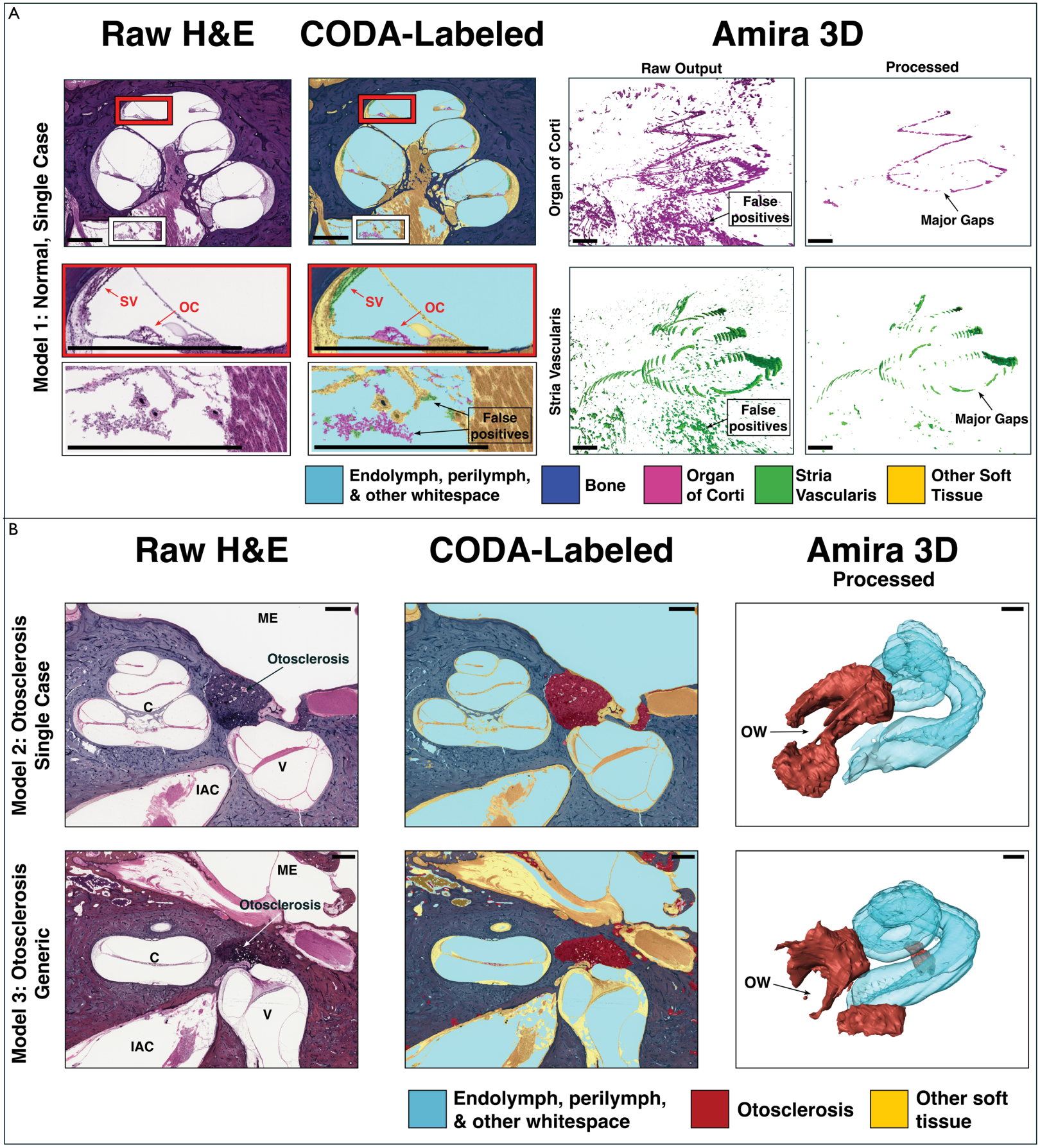
CODA demonstrates reasonable segmentations based on pixel level accuracy and 2D visual checks, however 3D reconstruction quality depends on structure size. **(A)** Model 1 on a held-out section from a normal temporal bone, shown as histology and labeled overlay. Colored boxes denote high-magnification views. Right, organ of Corti (magenta) and stria vascularis (green) reconstructed in Amira before and after processing (size filtering and interpolation of 9 sections). Poor 3D reconstruction quality driven by 180µm section gaps and false positive annotations. (B) Model 2 (single-specimen) and Model 3 (generic) on held-out slides, shown as histology, labeled overlay and reliable 3D reconstruction of otosclerosis. C, cochlea; IAC, internal auditory canal; OW: oval window; ME, middle ear; V, vestibule. All scale bars are 1 mm. *Alt text: (A) Left, a normal cochlea stained with H&E beside the same section colored by tissue class. Two boxes are enlarged below showing the organ of Corti, stria vascularis, and representative incorrect labels. Right, 3D organ of Corti (magenta) and stria vascularis (green) before and after processing. (B) Top (model 2) and bottom (model 3) row showing an H&E image, the same section colored by tissue class, and a 3D reconstruction. In both rows, an otosclerosis lesion is labeled in red*.

**Table 1.** All three CODAvision models exceeded 95% per-class precision and recall on previously unseen data.

| **Class** | **Precision (%)** | **Recall (%)** | **F1 (%)** |
|---|---|---|---|
| **Model 1: Normal Cochlea, Single Case (accuracy 97.9%)** |  |  |  |
| Whitespace | 97.8 | 96.4 | 97.1 |
| Other Soft Tissue | 97.5 | 98.8 | 98.1 |
| Bone | 99.8 | 99.9 | 99.9 |
| Stria Vascularis | 97.4 | 98.8 | 98.1 |
| Organ of Corti | 97.0 | 95.6 | 96.3 |
| **Model 2: Otosclerosis, Single Case (accuracy 98.7%)** |  |  |  |
| Whitespace | 96.0 | 99.8 | 97.8 |
| Soft Tissue | 99.6 | 96.1 | 97.8 |
| Bone | 99.6 | 99.8 | 99.7 |
| Otosclerosis | 99.9 | 99.3 | 99.6 |
| **Model 3: Otosclerosis, Generic (accuracy 98.7%)** |  |  |  |
| Whitespace | 99.8 | 99.9 | 99.9 |
| Soft Tissue | 98.4 | 99.6 | 99.0 |
| Bone | 96.7 | 98.3 | 97.5 |
| Otosclerosis | 99.9 | 96.9 | 98.4 |

CODAvision uses semi-automated thresholding where the user selects thresholds separating tissue from background in a subset of images. The average threshold is then applied uniformly to all images. Although this averaged threshold strategy is efficient, we found Amira to allow for more accurate delineation of distinguishing perilymph and endolymph from other tissues, when there was significant slide-to-slide variability.

We reconstructed the right temporal bone of a donor with bilateral clinical otosclerosis. Model 2 trained on a single annotated temporal bone with a dedicated otosclerosis class achieved per-class precision, recall, and overall accuracy above 95%, with the classifications confirmed on visual inspection (Table 1; Fig. 2B).

To assess generalization, we trained Model 3 on the specimen with otosclerosis described above and an additional ten otosclerosis cases and applied it, without further annotation, to a testing specimen not represented in the training dataset. The model achieved precision and recall above 95% for each class, as well as overall accuracy above 95% (Table 1; Fig. 2B). Visual inspection showed an increase in false-positive otosclerosis labels at the periphery; however, these were small, spatially disconnected, and excluded via size filtering before 3D reconstruction.

### Registration

When the default CODA image registration pipeline was applied to the specimen, the elastic registration step introduced tissue warping that distorted the celloidin-embedded temporal bone (Fig. 3). Celloidin has robust preservation and is not prone to the same distortions as paraffin embedding. The warping persisted when the tile size (szE) and distance between tiles (diE) within the *calculate_image_registration* function were increased or decreased. We therefore used the output of the CODA rigid registration step alone, which improved alignment by eliminating the elastic distortion (Fig. 3). The same set of sections was additionally registered using the least-squares method in Amira, yielding a smoother and more qualitatively accurate registration (Fig. 3). The Amira interface further allowed erroneous section flips to be identified and individual sections to be re-registered on a per-section basis, without modifying and rerunning the MATLAB script for registration of the entire stack.

**Figure 3.**
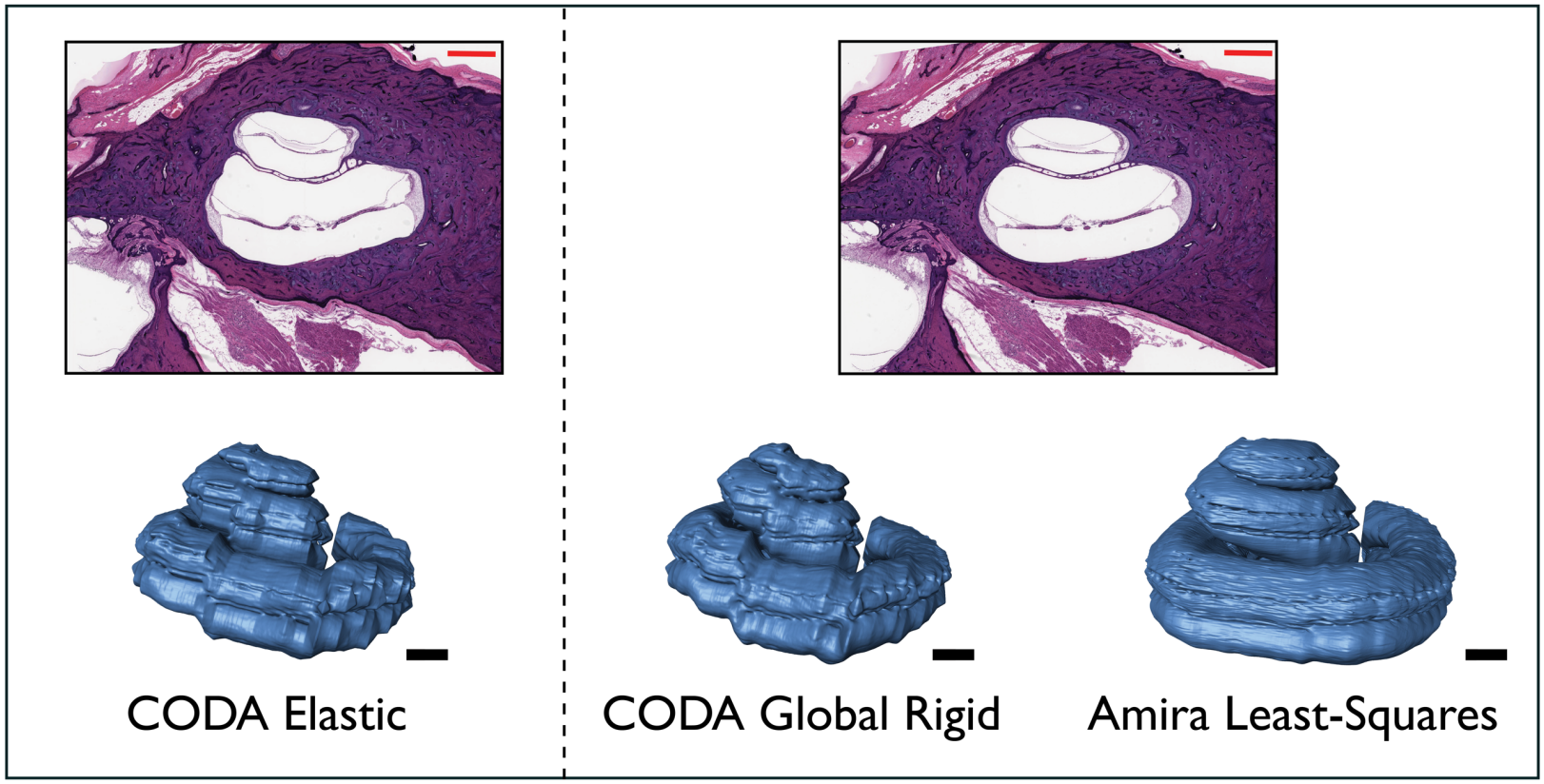
Rigid least-squares registration produces the most anatomically accurate reconstruction of the cochlea. 3D reconstructions of the same temporal bone are shown using CODA default (rigid and elastic), CODA global rigid only, and Amira least-squares alignment. 2D distortions during the elastic step can be further seen on the left compared to the raw H&E on the right. Scale bar represents 1 mm. *Alt text: Left, an H&E image with elastic registration performed showing the deformed slice, with a 3D reconstruction with jagged edges shown below. Right, the raw H&E image of the same slice as before, with CODA global rigid and Amira least-squares reconstructions in 3D*.

### Otosclerosis Cohort Characteristics

Of the 59 otosclerosis cases, 42 (71.2%) were female and 17 (28.8%) were male (Table 2, Fig. 4A). The median age at audiogram was 71.9 [IQR 62.7–80.2] years, the median age at death was 75.5 [IQR 68.2– 84.9], and the median audiogram-to-death interval was 3.0 years [IQR 0.8–8.7]. Thirty-eight cochleae met criteria for mixed/SNHL hearing loss and 21 (35.6%) had conductive hearing loss only. Separately, endosteal involvement was present in 38 (64.4%) of cases (Table 2, Fig. 4A).

**Figure 4.**
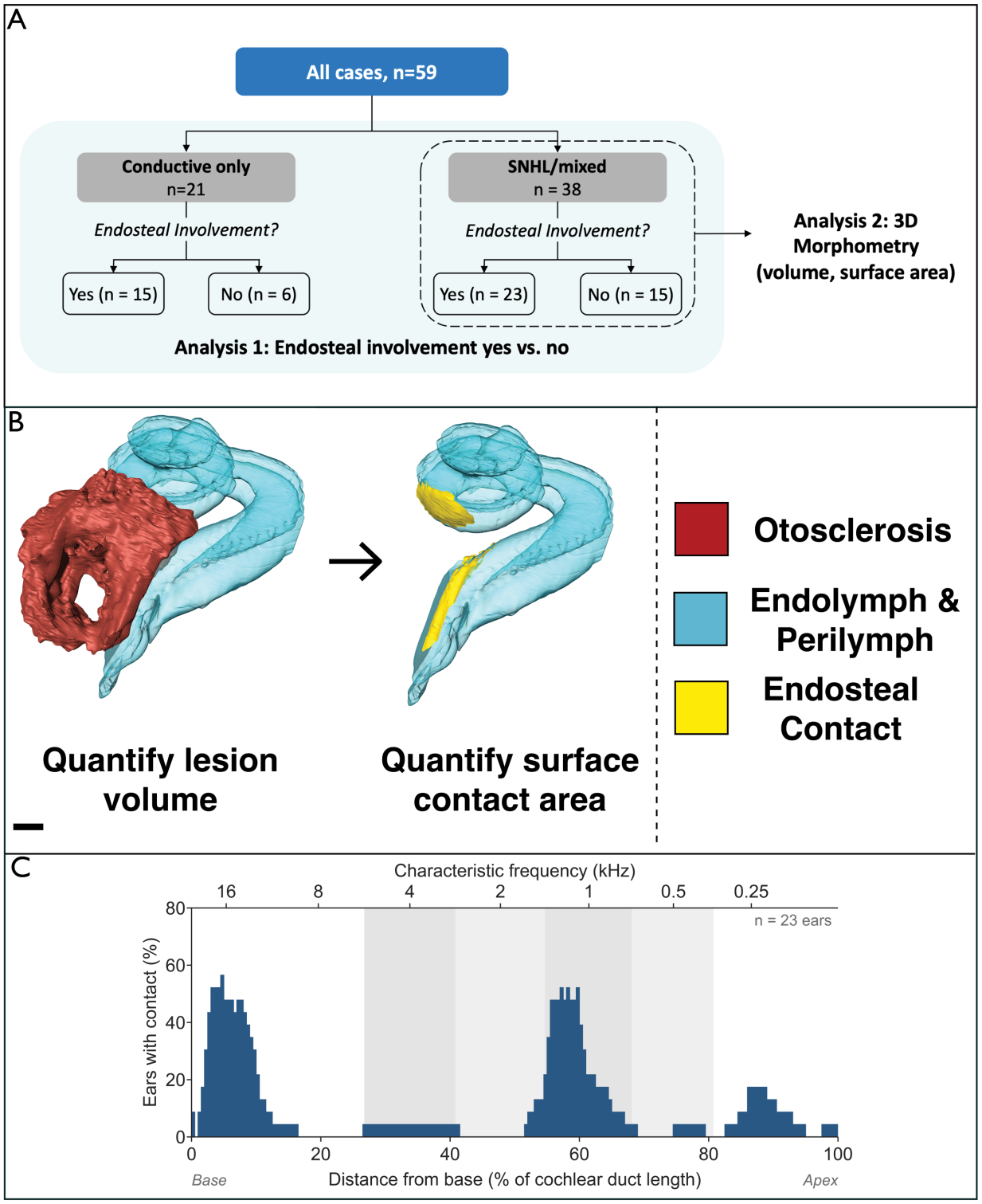
3D reconstruction enables measurements that are not possible on 2D sections, including total otosclerotic lesion volume, and the area and location of cochlear endosteum involvement. (A) Otosclerosis patient cohort information. (B) Representative SNHL/mixed case shown with the left demonstrating the otosclerotic lesion used to measure total volume and the right with the lesion hidden and demonstrating the endosteal surface that it contacts (yellow). Vestibular involvement past the end of the scala media was excluded. (C) Location of endosteal contact along the cochlear duct, with bars showing the percentage of ears at each position from base to apex (0 – 100%) and characteristic frequency (Greenwood function) where shaded bars mark half-octave windows around audiometry test frequencies. Scale bar represents 1 mm. *Alt text: (A) Flow chart with 59 cases split into 21 conductive hearing loss only and 38 with sensorineural or mixed hearing loss. Each group is split by endosteal involvement. The sensorineural/mixed hearing loss group is used for analysis 2 examining 3D morphometry. (B) method of quantification with a red otosclerosis lesion shown and with the lesion hidden a yellow patch showing endosteal involvement. (C) Histogram of percentage of ears with endosteal involvement along the cochlear duct, with characteristic frequency on the top axis*.

**Table 2.**
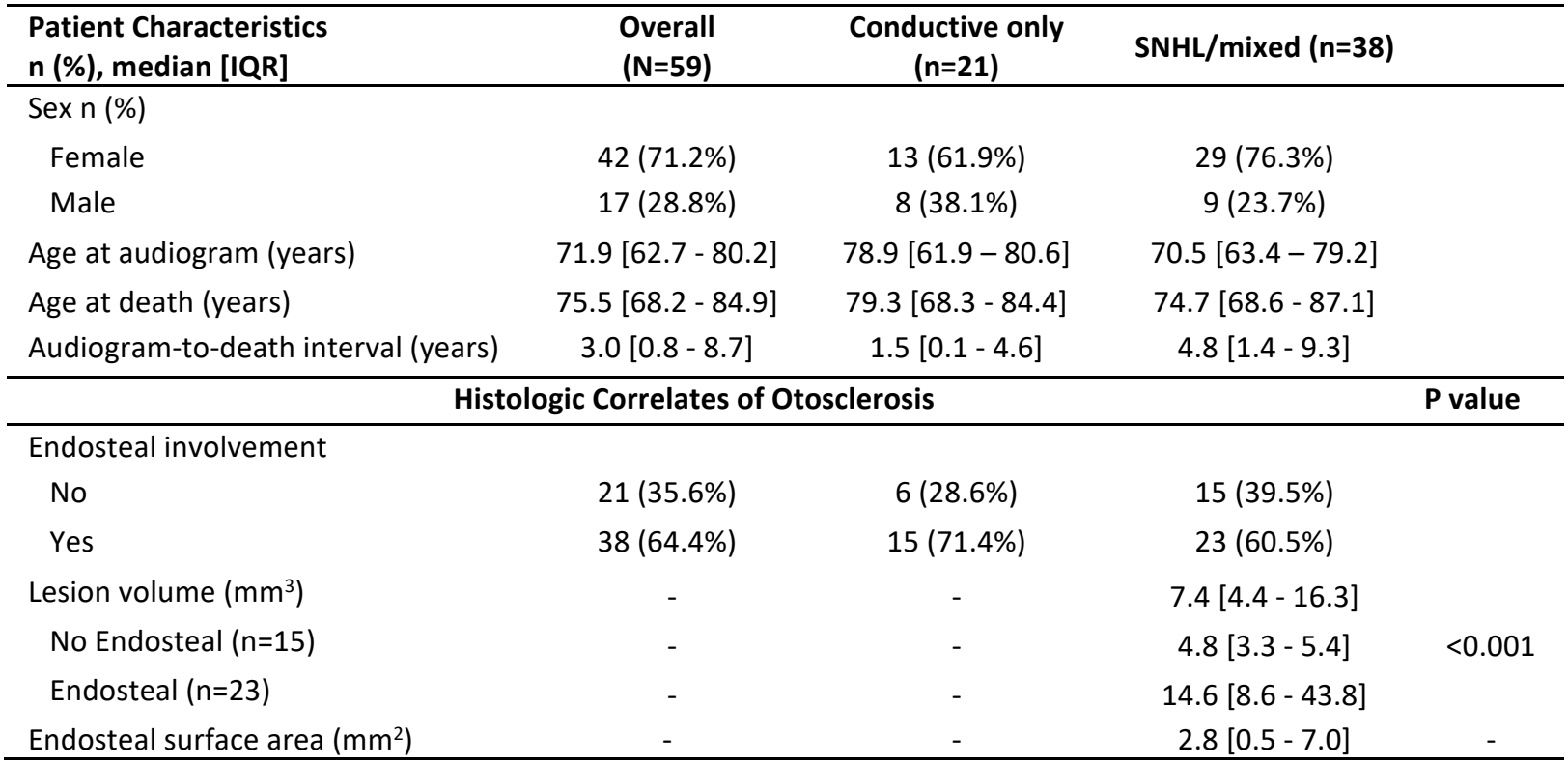
Demographic and clinical characteristics of the otosclerosis cohort and morphometric characteristics of otosclerotic lesions in SNHL/mixed hearing loss cases. IQR: interquartile range. Wilcoxon rank sum test for p value.

| **Patient Characteristics**<br>**n (%), median [IQR]** | **Overall**<br>**(N=59)** | **Conductive only**<br>**(n=21)** | **SNHL/mixed (n=38)** |  |
|---|---|---|---|---|
| Sex n (%) |  |  |  |  |
| Female | 42 (71.2%) | 13 (61.9%) | 29 (76.3%) |  |
| Male | 17 (28.8%) | 8 (38.1%) | 9 (23.7%) |  |
| Age at audiogram (years) | 71.9 [62.7 - 80.2] | 78.9 [61.9 – 80.6] | 70.5 [63.4 – 79.2] |  |
| Age at death (years) | 75.5 [68.2 - 84.9] | 79.3 [68.3 - 84.4] | 74.7 [68.6 - 87.1] |  |
| Audiogram-to-death interval (years) | 3.0 [0.8 - 8.7] | 1.5 [0.1 - 4.6] | 4.8 [1.4 - 9.3] |  |
| **Histologic Correlates of Otosclerosis** |  |  |  | **P value** |
| Endosteal involvement |  |  |  |  |
| No | 21 (35.6%) | 6 (28.6%) | 15 (39.5%) |  |
| Yes | 38 (64.4%) | 15 (71.4%) | 23 (60.5%) |  |
| Lesion volume (mm<sup>3</sup>) | - | - | 7.4 [4.4 - 16.3] |  |
| No Endosteal (n=15) | - | - | 4.8 [3.3 - 5.4] | <0.001 |
| Endosteal (n=23) | - | - | 14.6 [8.6 - 43.8] |  |
| Endosteal surface area (mm<sup>2</sup>) | - | - | 2.8 [0.5 - 7.0] | - |

### 3D Reconstruction of Otosclerosis Cohort with Mixed/SNHL

Cases with mixed/SNHL were 3D reconstructed (Fig. 5). Proportion of cases with mixed/SNHL hearing loss did not differ between cases with and without endosteal involvement (60.5% vs 71.4%; risk difference -10.9 percentage points, 95% CI -32.5 – 14.6; OR 0.62, 95% CI 0.16 – 2.18; p = 0.571) (Fig. 6A). BC threshold pure-tone average also did not differ (median 15.9 [IQR 8.0 – 23.4] vs 27.6 [13.6 – 37.0]; Hodges-Lehmann difference -6.1, 95% CI -14.5 – 2.6; W = 315.5; p = 0.189) (Fig. 6B).

**Figure 5.**
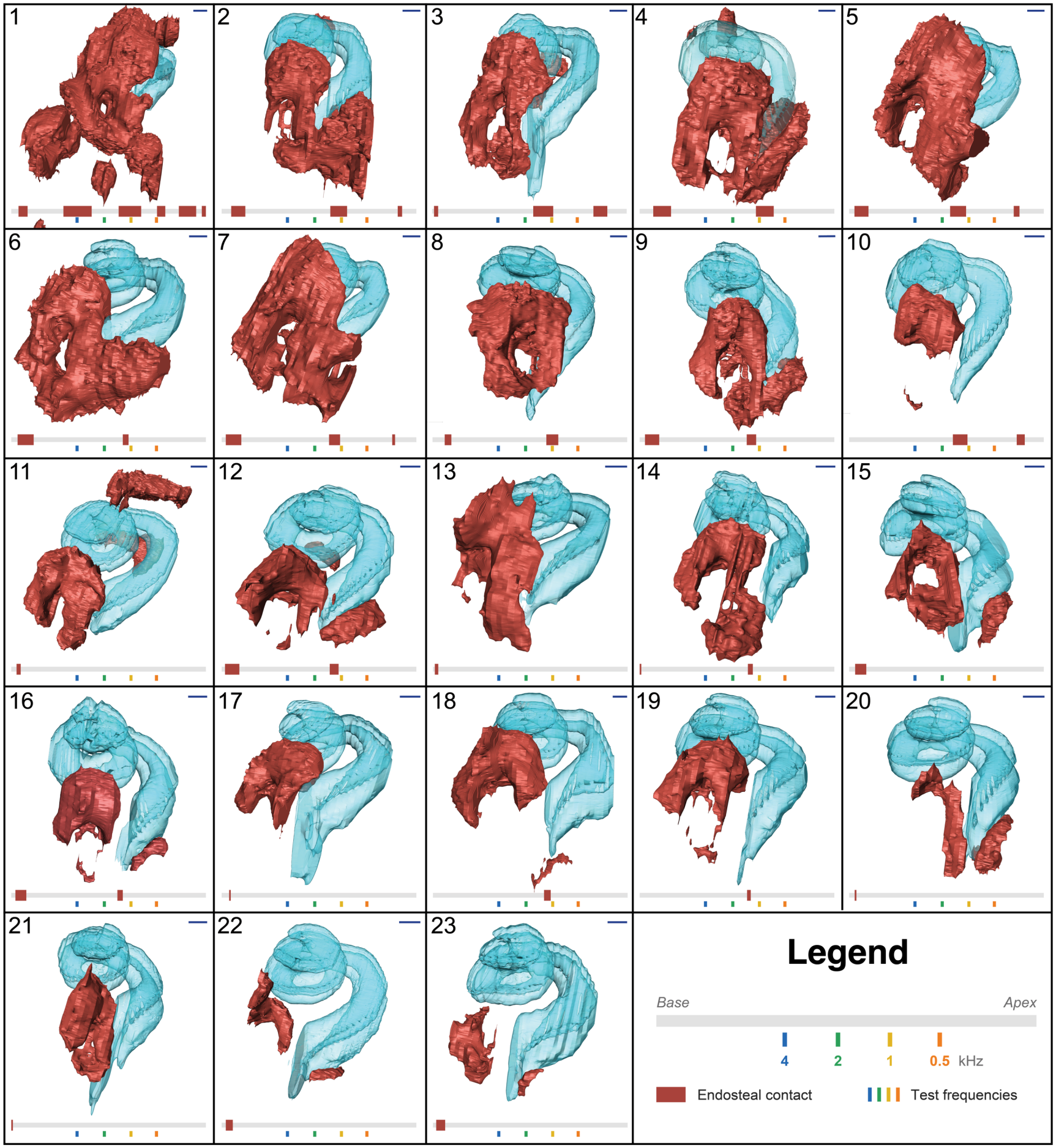
Endosteal Involvement in mixed/SNHL ears. Three-dimensional reconstructions of otosclerotic lesions (red) and the scala (blue) in ears with endosteal involvement (n=23), numbered from greatest to least endosteal surface area. The strip under each reconstruction shows where the lesion contacts the endosteum (red) from base to apex, with colored ticks marking the tested frequencies. All left cochleae are mirrored to match orientation. All scale bars 1 mm. *Alt text: 23 3D reconstructions of the cochlear scala (blue) and otosclerotic lesions (red), numbered in order of decreasing endosteal surface area involvement*.

**Figure 6.**
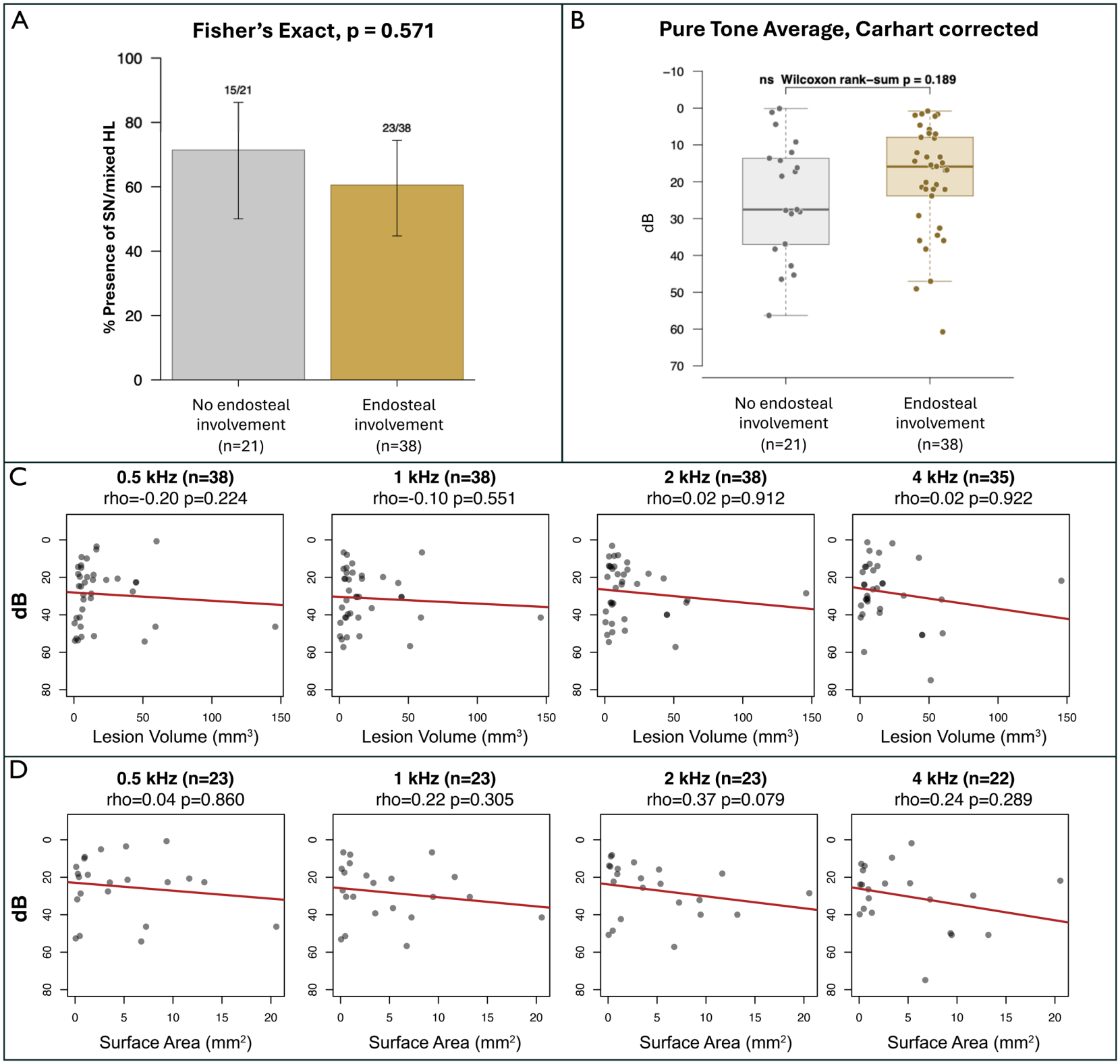
Endosteal involvement, lesion volume, and endosteal surface area were not associated with bone-conduction hearing thresholds. (A) Presence of mixed/sensorineural hearing loss in endosteal involvement group vs. no involvement group. Nonsignificant p value of p = 0.571 computed with Fisher’s Exact Test. Bars show the Wilson 95% confidence intervals. (B) Pure tone average of endosteal involvement group vs. no endosteal involvement group. Nonsignificant p value of p = 0.189, using Wilcoxon rank-sum. (C) Per-frequency age/sex adjusted BC thresholds versus lesion volume (all SNHL/mixed cases) and (D) surface area (all SNHL/mixed cases with endosteal involvement). Spearman’s correlation, all p > 0.05. All available data are used for each graph; any number discrepancies among the volume graphs or surface area graphs are due to unavailable data at that frequency. Red line is the ordinary least-squares linear regression of hearing threshold on lesion size and surface area. *Alt text: (A) Bar chart showing 71% of no endosteal involvement ears and 61% with endosteal involvement have mixed/SNHL. (B) Box plots show no significant differences in median bone conduction thresholds for endosteal involvement versus not (C, D) Scatterplots at four frequencies of bone conduction threshold versus lesion volume and surface area respectively*.

Among the 38 mixed/SNHL cases the median total otosclerotic lesion volume was 7.4 mm^3^ [IQR 4.4– 16.3] (Table 2, Fig. 4B, 5). The most frequent locations of endosteal involvement were at discrete locations, located in the basal 15% of the cochlea, 50 – 70% along the cochlear duct, and a less frequent area in the apical 20% (Fig. 4C). These regions corresponded to characteristic frequencies of approximately 16 kHz, 0.7–1.4 kHz, and ∼.25 kHz. Cases with endosteal involvement had significantly greater total lesion volumes than those without (median 14.6 [IQR 8.6–43.8] vs. 4.8 [IQR 3.3–5.4] mm^3^; Hodges-Lehmann difference 10.8, 95% CI 5.0 – 30.5; W = 303; p<0.001). Among the 23 cases with endosteal involvement (60.5%), the median involved endosteal surface area was 2.8 mm^2^ [IQR 0.5–7.0] (Table 2). Among all mixed/SNHL cases, neither total lesion volume nor surface area of endosteal involvement correlated with bone conduction thresholds at any frequency (0.5, 1, 2, 4 kHz) (Fig. 6C, 6D). Results were also not significant when one ear per donor was analyzed. Sub-analyses based on location were limited to cases with endosteal involvement in the 1 kHz region (± ½ octave), because too few lesions occurred at other measured frequencies. Neither lesion volume nor endosteal surface area was associated with BC thresholds at 1 kHz (Supplement Fig. 2).

## Discussion

We report that CODA/CODAvision can be applied to the human temporal bone to produce high-throughput, multi-class segmentation and 3D reconstruction of the cochlea. We additionally demonstrate its application to otosclerosis as an example of how this technology could be applied to advance otopathology research. We characterize the unique challenges of applying it to temporal bone compared to previously studied tissue types and identify where the existing pipeline performs well and where it requires adaptation.

### Segmentation

The segmentation approach transferred to temporal bone histology despite the substantial heterogeneity of the tissue (Fig. 2). It is imperative that the user strictly adheres to CODAvision guidance on annotation, including class nesting and priority, class balance, annotation placement, resolution, and error identification (14). The strong pixel-level performance suggests that using the default U-Net architecture and parameters combined with accurate annotations across the morphological diversity of each class and the class-priority and whitespace-handling conventions we describe is sufficient to segment. We note, however, that pixel-level precision and recall on testing annotations can overstate performance if annotation regions undersample difficult class boundaries. Visual inspection by an experienced histopathologist therefore remains an essential part of evaluation.

Structure size directly relates to reconstruction quality. The organ of Corti and stria vascularis, despite demonstrating high pixel-level performance, could not be reconstructed with sufficient continuity at the current slice thickness. We attribute these limitations to the combination of small structure size, 180 µm thick gaps between sections, and false positive labels in the segmentation process, which together limit the ability to interpolate and accurately reconstruct these structures. However, quantitative analysis and high-quality 3D reconstructions of smaller cochlear structures may be feasible with more frequent intervening sections or alternative methods.

Otosclerosis served as a natural disease-specific application as it is defined by the emergence of a pathological tissue class within the otic capsule, where histopathology offers the most detailed post-mortem characterization of this process (54). Importantly, this enabled a morphometric analysis that is difficult to achieve in 2D sections or through manual 3D segmentation at scale. We quantified the total volume and the involved surface area, demonstrating future applicability for quantification and analysis of various otopathologic questions. The mean total lesion volume in our cohort of 18.6 mm^3^ (median 7.4, range 0.5– 146) was relatively comparable to the mean of 13 mm^3^ (range 0.1–117 mm^3^) reported by Bloch and Sørensen using design-based stereology given the presence of outliers in both studies, with both datasets showing right skewed distributions (44).

### Registration

There were challenges in adapting CODA’s registration approach to the temporal bone (13). CODA’s elastic step models local tissue warping that arises during paraffin sectioning and handling of soft tissue. However, celloidin-embedded temporal bone is rigid and exhibits comparatively little warping, so the elastic stage offered limited benefit while distorting the known geometry of the otic capsule (Fig. 3) (55). Furthermore, even with the elastic stage disabled, the Amira-based least squares approach produced a qualitatively smoother and more anatomically faithful reconstruction of the cochlea (Fig. 3). The original CODA study reported ∼95% registration similarity at distances up to 20 µm apart, but did not assess distances as large as 180 µm, suggesting that the spacing in our collection may exceed CODA’s validated distance (13).

### SNHL in Otosclerosis

In the first correlation of 3D otosclerosis morphometry with audiometric data, to our knowledge, we did not identify an association between the degree of endosteal involvement or the total lesion volume and bone conduction thresholds at any frequency among cases with mixed/SNHL (Fig. 6). Additionally, the number of cases meeting SNHL criteria did not differ between those with versus without endosteal involvement, and BC PTA did not significantly differ between these two groups. However, we did find that cases with endosteal involvement were associated with greater total lesion volumes.

Prior literature using 2D analysis has reported conflicting results in the association of endosteal involvement and hearing thresholds (41–43). Kwok and Nadol found that pairwise comparisons of mean BC thresholds between groups, including cochleae with and without endosteal involvement, did not differ significantly. Our findings were consistent, with no difference between those with endosteal involvement versus without. In Kwok and Nadol, when each group was compared with age-matched normative air-conduction thresholds, only cochleae with two or more sites of endosteal involvement showed increased BC thresholds compared to these age-matched controls (p = 0.05) (41). In our cohort, *both* cases with and without endosteal involvement had median BC thresholds above the age and sex matched ISO medians (15.9 and 27.6 dB respectively), however this was not the focus of this analysis. Instead, by reconstructing 38 cochleae in 3D and measuring lesion volume and endosteal surface area, we tested whether the extent of involvement, rather than just its presence compared to normal controls, relates to bone conduction thresholds.

An additional benefit of 3D reconstruction is the ability to map the tonotopic location of endosteal involvement, which, to our knowledge, has not been done in a cohort of this scale before (Fig. 4C, 5). Endosteal involvement was concentrated in three discrete regions near 16, 1, and 0.25 kHz. These are consistent with lesions anterior to the oval window and extending toward the lateral wall of the adjacent cochlear turn. The most common site, the basal ∼15%, corresponds to frequencies above those assessed by standard audiometry and few lesions involved the 2–4 kHz region. When we restricted analyses to lesions at the 1 kHz area (±1/2 octave), the only region with sufficient cases, volume and surface area were still not associated with local BC thresholds.

These findings suggest that lesion size and endosteal involvement are insufficient to fully explain the SNHL observed in otosclerosis, although moderate associations cannot be excluded. This is consistent with prior hypotheses that SNHL in otosclerosis is likely multifactorial and may depend on other characteristics of the lesion, such as degree of lesion activity and spongiosis, release of enzymatic mediators, or impacts on vasculature, rather than solely dimensions of involved area (33, 34). Also, it is possible that given other confounding factors, such as duration of deafness and age of onset, or insufficient power, we were unable to reject the null hypothesis. Additionally, the study population may be biased to those with a higher burden of disease, as these patients voluntarily enrolled for temporal bone donation.

We also acknowledge several limitations associated with reconstruction. First, the section-to-section spacing inherent to archival temporal bone collections introduces interpolation uncertainty in 3D reconstruction. Second, it is possible that the volume of otosclerosis is underestimated if the lesions extend beyond the sectioned temporal bone. Additionally, the reconstruction and morphometry steps depend on commercial Amira software, which constrains the completely open-source workflow envisioned by the CODAvision authors. However, many of these functions can plausibly be reproduced with open-source tools such as 3D Slicer.

Importantly, these findings also demonstrate a research utility of CODA in temporal bone studies and the potential application to various other otologic disease. Future studies have the potential to combine deep-learning histologic reconstruction with other imaging modalities such as µCT that are unaffected by section spacing but cannot be used to visualize cellular-resolution tissues (6, 8, 9). Because CODA produces a registered 3D coordinate framework, it could also be applied to intervening sections with alternative staining and parallel the integration of CODA with spatial genomics and transcriptomics in other organ systems (18–20).

## Conclusion

We demonstrate that the CODA/CODAvision pipeline can be adapted to human temporal bone histology, for segmentation and 3D reconstruction of the cochlea. Specifically, we further evaluate its utility given certain limitations in otopathology collections and identify suitable structures for application of this tool. In the first study correlating 3D otosclerosis morphometry with ante-mortem audiograms, endosteal involvement was associated with significantly greater lesion volume, and endosteal involvement clustered at discrete tonotopic sites. Neither degree of endosteal involvement nor lesion volume was associated with pure-tone BC audiometry, suggesting lesion size and endosteal surface area alone may be insufficient to explain SNHL in otosclerosis. This framework provides a scalable foundation for future 3D and histopathologic research of otologic disease.

## Acknowledgment

The authors are appreciative of the donors who have donated their temporal bones and the families who assisted with donations through the NIDCD National Temporal Bone Registry.

## Author Contributions

JKK and AMQ conceived and designed the study. JKK, MZ, AKH, PPB, and AMQ reviewed the histology samples, labeled the slides, and gathered the clinical data. JKK analyzed the data and wrote the initial draft. AMQ supervised the project. All authors reviewed and approved the final manuscript.

## Statement of Ethics

This study was reviewed and approved by the Mass General Brigham Institutional Review Board, under the protocol 2021P001593. Archival temporal bone specimens were obtained in accordance with ethical standards and with written informed consent from donors or their legal representatives.

## Data availability

The data that support the findings of this study are available from the corresponding author upon request.

