## Supplemental Data for "Three-Dimensional Microanatomical Reconstruction of the Human Inner Ear Using Deep-Learning Segmentation: Application of CODA to Sensorineural Hearing Loss in Otosclerosis"

**Supplement Figure 1**. **Deep learning interpolation (InterpolAI) across a 180-µm gap did not correctly reconstruct cochlear microanatomy** **(53).** Scale bar represents 1 mm.

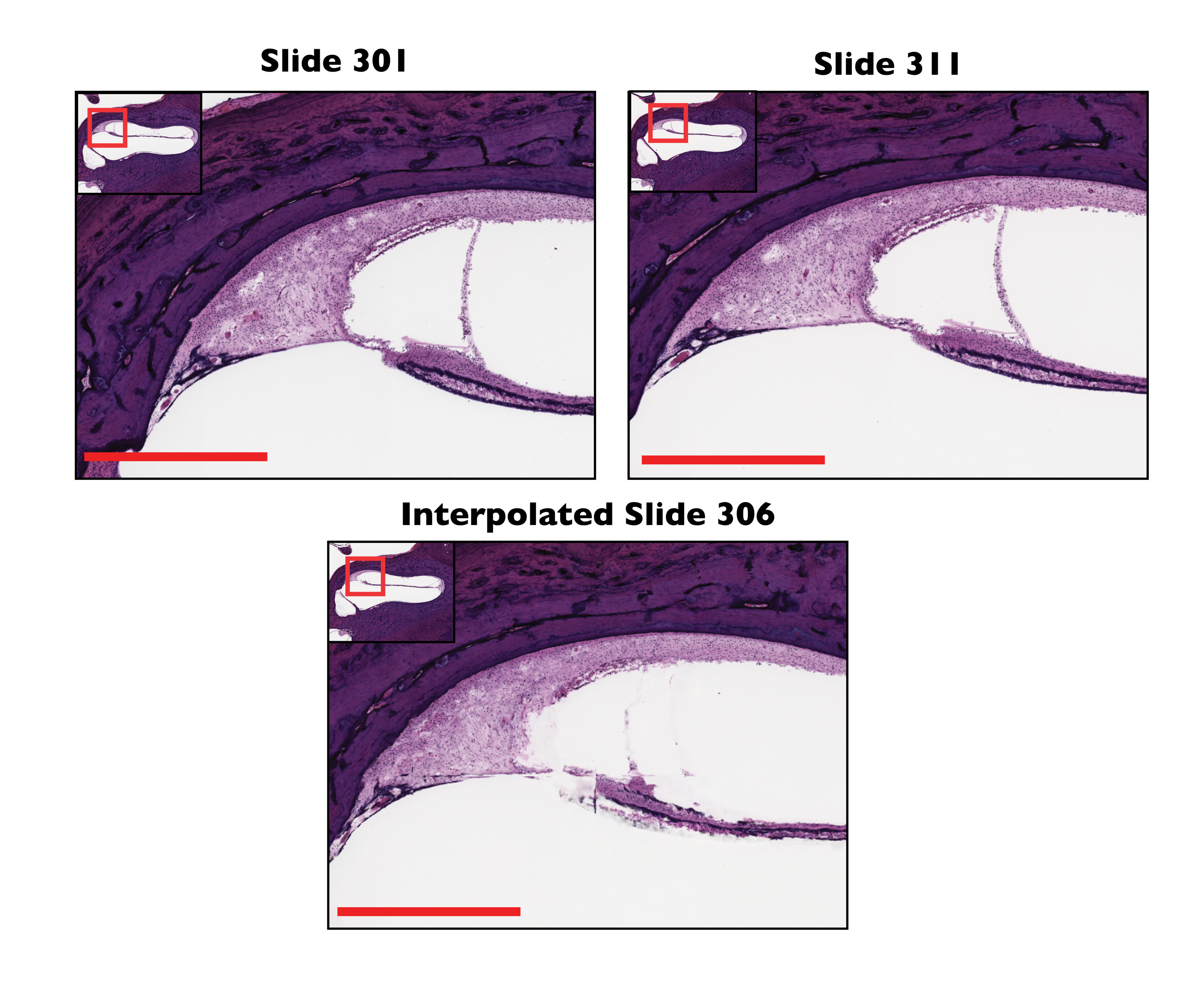

**Supplement Figure 2. Cases with endosteal involvement at 1kHz (+/- half octave) using Greenwood map did not have volume or endosteal surface area significantly associated with 1kHz BC thresholds.** Red line is the ordinary least-squares linear regression of hearing threshold on lesion size and surface area.

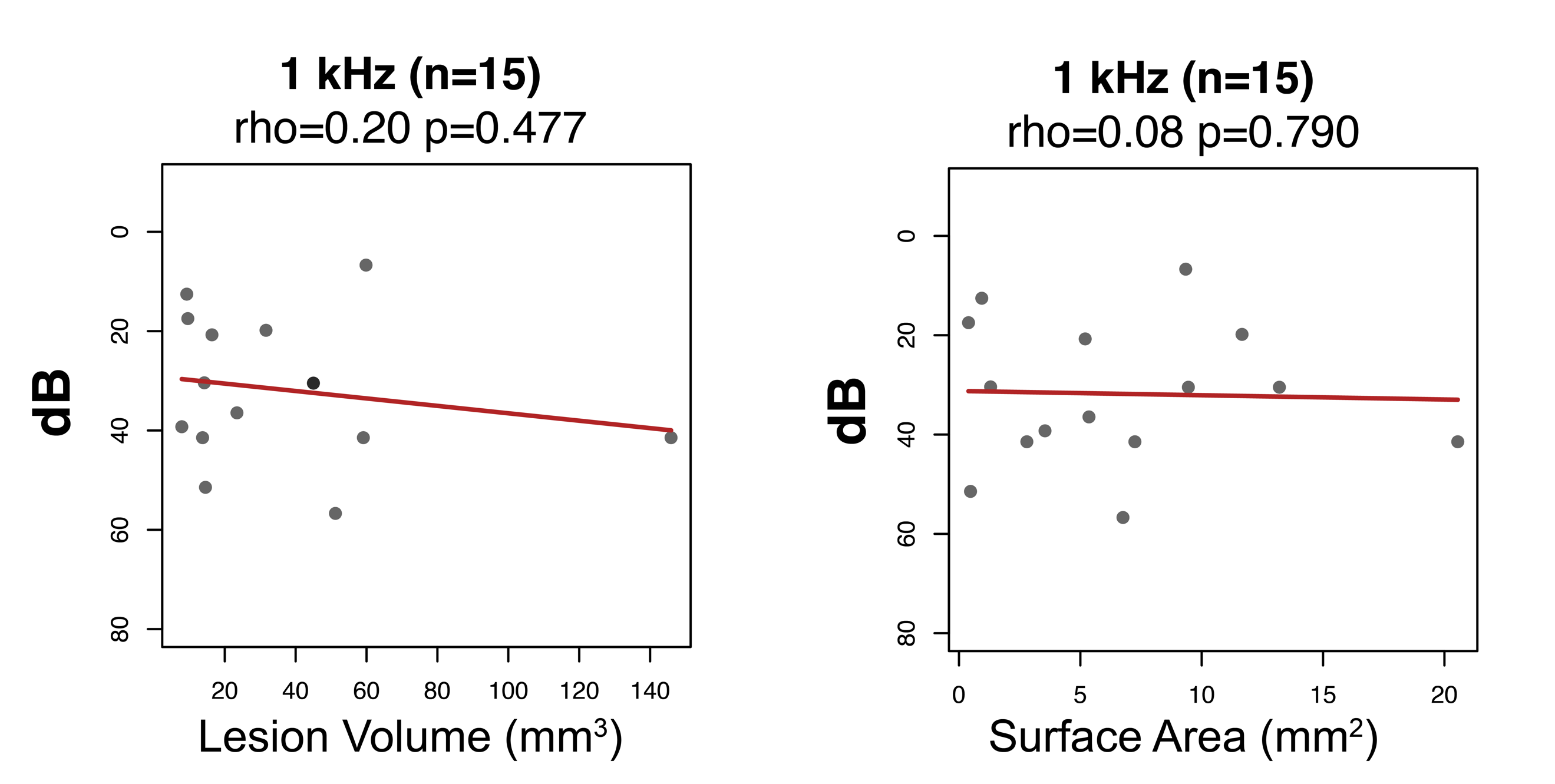
